# LINKING EARLY ROOT SYSTEM ARCHITECTURE TRAITS TO DROUGHT TOLERANCE IN PEA

**DOI:** 10.64898/2026.12.10.773072

**Authors:** Mathias Coulon, Léo Bunel, Benoît Porcheron, Caroline Artault, Mariane Chedid, Jordan Mousset, Jean Pylouster, Bruno Mercier, David Helbert, Joan Doidy, Nathalie Pourtau, Cécile Vriet

## Abstract

Pea (*Pisum sativum*) is a protein-rich grain legume whose growth and yield are increasingly threatened by drought under climate change. Changes in root system architecture, which condition the efficiency of water uptake, are considered to delay dehydration and promote plant tolerance to drought. To identify root developmental traits associated with a higher tolerance to water deficit, ten pea cultivars were screened in a rhizobox system and grown under well-watered (80% of field capacity) or water-deficit condition (40% of field capacity) during their vegetative growth. Varieties KAYANNE and CAPTUR showed contrasting responses to water deficit: KAYANNE reached the two-leaf stage earlier than CAPTUR. KAYANNE also showed redistribution of its lateral roots, favouring development in the deeper soil strata under water deficit. By improving water foraging, this strategy may contribute to higher stress tolerance. When applied at the reproductive stage, water deficit also impacted phenotypic traits in both cultivars. However, KAYANNE exhibited a more stable seed production and storage content, including starch and soluble protein contents, than CAPTUR. Advancing artificial intelligence-based image analysis will be key to scaling up such measurements. By linking early root architecture responses and reproductive performance under water deficit, this study supports early-stage root phenotyping as a relevant approach to identify pea ideotypes with enhanced tolerance to water deficit.

## 1. INTRODUCTION

Pea (*Pisum sativum*) is a legume crop cultivated for the high nutritional value of its seeds, which are characterized by high levels of starch, soluble sugars, fibres, vitamins and minerals, and an average of 25% protein content. Its cultivation thereby offers an alternative to animal protein for human consumption and an important source of proteins for animal feed (Sandberg, 2011). As a legume, pea is able to establish symbiotic relationships with soil bacteria (*Rhizobium leguminosarum*) and fix atmospheric nitrogen, and is therefore also used in crop rotation or as intercrop to reduce chemical fertilizer use and improve soil quality (Barbieri et al., 2023; Kakraliya et al., 2018).

In the context of climate change, crops will be subjected to increasingly intense and frequent drought episodes (Hirabayashi et al., 2008). This results in a reduction in water availability, which is particularly detrimental to legume crops. In the field, spring peas are frequently exposed to water deficit during flowering and seed development, which has a significant impact on plant productivity. Consequently, lower seed numbers and thousand-grain weights are observed, causing severe yield fluctuations that undermine crop’s economic profitability (Bénézit et al., 2017; Guilioni et al., 2003). Climate change, by making drought periods more intense, frequent, and earlier in the year, also affects the early vegetative stages of crops, including grain legumes (Nadeem et al., 2019; Seneviratne et al., 2021).

When a water deficit occurs, plants devote a significant proportion of the energy captured by photosynthesis to counteract the effects of this stress. In *Arabidopsis thaliana*, this results in marked changes in root system architecture and an increase in the *root:shoot* ratio since root development is slowed during stress, but to a lesser extent compared with above-ground parts (Durand et al., 2016). This stress response has also been observed in pea cultivars (Baigorri et al., 1999) and other legume crops (Kodadinne Narayana et al., 2024). Since roots play a crucial role in acquiring water and mineral elements, studying the root architecture system of pea should contribute to improve its tolerance to drought. Significant variations in root architecture traits were observed in a core collection of 330 pea accessions. Among them, taproot length ranged from 181 to 433 mm, while root and shoot dry weight ranged from 6 to 57 mg and 13 to 104 mg, respectively, in 14 days old seedlings grown *in vitro* (McPhee, 2005). At equivalent sowing dates, some cultivars could therefore have an advantage in the face of early drought stress. This genetic diversity in root system architecture needs to be considered in plant breeding, with the aim of obtaining cultivars more tolerant to drought (Morin et al., 2022b).

Although crop breeding remains primarily focused on final yield, understanding root system architecture through combined phenotyping approaches offers critical levers to enhance yield stability under stress conditions (Paez-Garcia et al., 2015). Importantly, early-stage traits have been shown to correlate with drought tolerance during later reproductive stages in the field (Peirone et al., 2018). Thus, Comas et al, (2013) proposed that assessing root traits at early stages of plant development might provide relevant proxies for mature-stage traits. Therefore, understanding the effects of drought stress on early plant growth traits, including root architecture traits, could provide valuable insight for identifying pea tolerant genotypes and for sustaining its yield in a context of global warming. Reproducible and accurate phenotyping analyses appear to be essential to identify differences in RSA and the underlying genetic mechanisms. However, field root phenotyping remains technically challenging. Soil heterogeneity and interactions between genotypes and environments limit the precise evaluation of RSA traits. In contrast, evaluating root traits of young soil-grown plants under semi-controlled greenhouse conditions provides a high-throughput and repeatable approach for early screening. However, image analysis of root systems from plants grown in soil over two weeks remains a major bottleneck. Additionally, manual extraction of RSA traits is time-consuming and limits the number of genotypes that can be screened. Deep-learning models for root segmentation exist (Yasrab et al., 2019), but they were trained on other species such as wheat, *Arabidopsis thaliana*, or rapeseed, and few have been adapted to pea roots. To address this limitation, the manually annotated dataset generated in this study was also used to fine-tune a convolutional neural network (RootNav 2.0; Yasrab et al., 2019) and evaluate its applicability to automated pea root phenotyping.

To identify root architecture traits associated with drought tolerance at early vegetative stages in pea, the developmental kinetics and biomass production of ten pea varieties were analysed up to the BBCH 12 stage (Weber and Bleiholder, 1990) under optimal (80% of the field capacity, FC) and water deficit conditions (40% FC; Morin et al., 2023) using rhizobox (Durand et al., 2023). Among these varieties, two of them, KAYANNE (used as a reference cultivar) and CAPTUR (a recently registered elite cultivar), were selected for an in-depth characterisation of their root architecture traits. To assess whether tolerance is consistent across developmental stages, both varieties were further exposed to water deficit during flowering and submitted to a comprehensive set of phenotypic and physiological analyses with a focus on seed production and quality. Ultimately, this integrative phenotyping approach provides a valuable framework to facilitate the identification of drought-resilient pea cultivars.

## 2. MATERIAL AND METHODS

### 2.1. Plant material

The ten varieties of spring pea (*Pisum sativum*) analysed in this study and commercialised by the French crop varieties companies (KWS Momont, Lemaire Deffontaines and RAGT Semences) are coded with the letters A to J. All of them show an *afila* phenotype characterised by compound leaves with stipules at their base and two pairs of tendrils on each side of the petiole (Tayeh et al., 2024). All varieties, except variety I, are yellow-grain varieties. The choice was made from varieties registered in the catalogue over the last 20 years. This selection includes varieties with contrasting yields and seed protein contents, as well as different genetic backgrounds. Two of them, namely the varieties E and F, which exhibited, respectively, low and high sensitivity to water deficit according to their development time to reach the BBCH 12 developmental stage (Weber and Bleiholder, 1990), were selected for in depth phenotypic analyses. Selection of these two varieties was also justified by additional criteria, including a synchronised flowering time. Variety E is KAYANNE, a reference pea variety registered in 2007 (KWS Momont), and variety F is CAPTUR (Lemaire Deffontaines), a recent cultivar registered in 2021.

### 2.2. General plant growth conditions

The substrate used to grow pea plants was a soil:sand mixture (2:3 v/v). In order to study the tolerance to water deficit, two water regimes were applied. The well-watered control and water deficit conditions corresponded, respectively, to the hydrated substrate at 80% and 40% of the field capacity (FC). This value of 40% was chosen based on previous work which demonstrated that it induces a state of marked stress in pea without completely compromising its reproductive functions (Morin et al., 2022a).

Seeds were surface sanitised with ethanol and then germinated for three days in a dark culture chamber maintained at a temperature of 22 °C, and transplanted into rhizoboxes or pots, depending on the cultivation system, as described below.

Cultivation of plants was carried out in a greenhouse with a photoperiod of 14 hours (7 am – 9 pm) complemented with artificial lighting (120 μmol.m^-2^.s^-1^) when natural light was below 150 W.m^-2^. Shade screens were deployed when outdoor light intensity exceeded 500 W.m^-2^ and removed when it dropped below 300 W.m^-2^. Temperatures were continuously controlled at a set temperature of 22 °C during the day and 18 °C at night. The daily minimum and maximum were measured to calculate degree-days (DD). The DD were cumulated over the entire duration of the crop, considering the first three days spent at 22 °C in the growth chamber, and used as a unit of time to compare the phenology of the different varieties (Olivier and Annandale, 1998; Truong and Duthion, 1993).

Plant phenology was monitored using the BBCH scale (Lancashire et al., 1991; Weber and Bleiholder, 1990) to track node development. The progression of node appearance was expressed as a function of thermal time (growing DD) accumulated since emergence. This standardised protocol was applied across all experimental trials to ensure consistency in developmental assessments.

### 2.3. Pea cultivation in Rhizobox and quantitative root profiling

Pre-germinated seeds were transplanted into rhizoboxes and grown under well-watered (80% field capacity, FC) or water-deficit (40% FC) conditions maintained by weighing, following Durand et al, (2023).

At harvesting time, root systems were photographed against a black background under controlled lighting using a Nikon D5200 camera (Tamron SP AF 90 mm f/2.8 lens; f/8.0 aperture). Images were analysed with Fiji (v2.9.0) and the SmartRoot plugin (v4.21; Lobet et al., 2011) to measure global RSA traits (primary root length, lateral root number, total root length) and to reconstruct the 2D root spatial profile at 0.5 cm depth intervals (Durand et al., 2023). Plants were harvested at the BBCH 12 stage. Shoots and roots were dried separately at 70 °C for 72 h to determine dry mass (DM) and the root:shoot ratio.

Initial plant screening was carried out on varieties A–J. In-depth plant phenotyping was performed across three additional independent experiments for varieties E (KAYANNE) and F (CAPTUR), with at least six biological replicates per condition per variety for each independent experiment.

### 2.4. Plant growth in pots, water deficit application, and developmental monitoring

Plant cultivation and protocol for water deficit treatment applied in pot at the reproductive stage were adapted from Morin et al, (2022a, 2023). Briefly, pre-germinated seeds were sown individually at a depth of 2 cm in 3.5 L pots filled with a soil:sand mixture (2:3 v/v) adjusted to 80% field capacity (FC). Pots were covered with a transparent polypropylene film for 4–5 days to maintain humidity during emergence. During the vegetative phase, plants were watered every two days at 9:00 am by weighing pots to maintain 80% FC, supplemented weekly with 50 mL of a low-nitrogen nutrient solution (Zuber et al., 2013). Given the relatively high nitrogen content measured in the soil (LDM laboratories), no nodule formation was observed on the plant roots during the experiment.

Different water conditions were initiated upon pollination of the first flower on the first reproductive node (N1). Well-watered (WW) controls were maintained at 80% FC throughout. For plants submitted to water-deficit (WD), irrigation was suspended for 5 days until reaching 40% FC, after which pots were weighed and watered daily to maintain 40% FC for 14 days (total treatment duration of 19 days after pollination, i.e., 19 DAP for the N1 flower).

To evaluate leaf node production kinetics across plant development, linear mixed-effects models (LMM) were fitted separately for the vegetative and reproductive stages. During the early vegetative phase, under constant optimal watering condition, leaf node kinetics were modelled using a first framework:

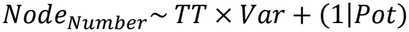

where variety (Var), thermal time (TT), and their interaction were set as fixed effects, while pot identity (Pot) was introduced as a random intercept to account for repeated measures on individual experimental units.

During the reproductive stage (above 1000 °Cd), following the application of the water deficit treatment, node production kinetics were analysed using a second model incorporating water status (WS):

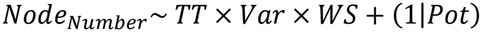

For both developmental stages, the phyllochron (i.e. the period between the appearance of two successive leaves) was calculated as the inverse of the estimated marginal means of linear trends (slopes) derived from the respective models.

Daily developmental monitoring recorded flower pollination dates, pod emergence, and the date pods exceeded the final stage of seed abortion (FSSA; pod thickness > 7 mm) measured with a pod gauge (Arvalis, Institut du Végétal ; Duthion and Pigeaire, 1991; Munier-Jolain and Carrouée, 2010). At harvest, plant height and individual internode lengths were quantified from calibrated stem photographs using ImageJ (Schindelin et al., 2012).

### 2.5. Water stress parameters and physiological analyses

From sowing to flowering, the evapotranspiration of the plants was assessed every two days and daily during the reproductive stage by weighing the pots on a weighing scale (OHAUS STX8200). The calculation of evapotranspiration was conducted for each plant. All physiological measurements were taken at 19 DAP, just before harvest at midday (between 11 a.m. and 1 p.m.). Stomatal conductance and chlorophyll fluorescence were measured on the abaxial surface of a stipule of the last leaf formed during the vegetative stage (known as leaf F_N-1_). Stomatal conductance was assessed for each individual plant using a porometer (AP4 Porometer, Delta-T Devices). Chlorophyll fluorescence was measured using a PAR-FluorPen FP 110 — LM/S (PSI — Photon Systems Instruments). Initially, the plants’ leaf F_N-1_ was subjected to darkness using clips for a period of 15 minutes. The measurements thus enabled the calculation of the three complementary parameters used to assess the efficiency of light energy conversion and dissipation at the level of photosystem II (PSII); Y(II), Y(NPQ) and Y(NO).

### 2.6. Soluble sugar and soluble protein status in harvested seeds

Starch contents were extracted from 8 to 12 mg of lyophilized seed tissue (N1, 19 DAP) and quantified according to Morin et al, (2023). Assays were performed using the Suc/Fru/D-Glc Assay kit and the Total Starch HK Assay kit (Megazyme) for soluble sugars and starch, respectively.

Soluble proteins were extracted from 20 mg of dry matter using a Tris-HCl buffer supplemented with DTT (25 mM Tris, 10 mM DTT, pH 7.5). After centrifugation (15 min, 10,000 g, 4 °C), the supernatant containing the soluble proteins was collected. The assay was performed using a modified Bearden method, employing Coomassie blue diluted one-fifth with 85% orthophosphoric acid. The extracts were then mixed with Triton X-100, sterile water and Bearden’s reagent, then incubated for ten minutes before being dispensed into a 96-well plate. Optical density readings were taken in the plate at a wavelength of 595 nm, using a BSA standard series (0 to 20 μg) prepared using the same reagent ratios.

### 2.7. Water stress and photosynthesis-related gene expression analysis

Samples were collected at midday, snap-frozen in liquid nitrogen, and stored at -80 °C. Analyses were performed on tissues harvested at two developmental stages: (i) early stage (BBCH 12; 150 mg root system and 100 mg shoot), and (ii) reproductive stage (19 DAP; root system and leaf F_N-1_).

Total RNA extraction, DNase I treatment, cDNA synthesis, and RT-qPCR amplification were performed as described by Morin et al, (2022a). Target gene expression was normalized to *Transcription Factor IIA* (*Psat5g118600*; Die et al., 2010), and relative expression was calculated using the 2^-ΔCt^ method (Schmittgen and Livak, 2008). All primers used in this study are listed in **Supp. Table 1**.

### 2.8. Data processing and statistical analysis

Data processing, calculations of root colonisation areas (using the *geometry* package), and statistical analyses were performed in R (R Core Team, 2023). Assumptions of normality and homoscedasticity of the data were verified before conducting two-way ANOVAs (factors: variety and water condition). Significant ANOVA effects were resolved using pairwise comparisons with false discovery rate (FDR) adjustments. Non-parametric Kruskal-Wallis followed by Dunn’s post-hoc tests (FDR-adjusted) were deployed when ANOVA assumptions were violated. The significance threshold for all analyses was set at α = 0.05.

Multivariate outliers in the root architecture dataset—defined by primary root length, lateral root number, total lateral root length, and average lateral root length—were identified using Mahalanobis distances (Rousseeuw and van Zomeren, 1990). Individuals exceeding the 95% confidence threshold (*Χ²* distribution, *df* = 4) were excluded from further analyses.

Leaf development kinetics were analysed using a linear mixed-effects model (LMM, *lme4* package) with thermal time, variety, water condition, and their interactions as fixed effects, and individual plant as a random intercept. Model assumptions were validated using the *performance* package. Pairwise comparisons of development rates (slopes) were performed using estimated marginal trends (*emtrends*, *emmeans* package) with Kenward-Roger degrees-of-freedom approximation and Tukey’s HSD p-value adjustment.

## 3. RESULTS

### 3.1. Pea varieties are differentially impacted by water deficit at an early stage of vegetative growth

In order to explore the importance of the modulation of root architecture traits in response to water deficit on the resilience of pea to this stress, we screened out the developmental time of ten pea varieties subjected to a water deficit of 40% of FC applied from the germination to the BBCH 12 vegetative developmental stage in comparison to a well-watered control condition (80% of FC).

The results revealed contrasted development kinetics in response to water deficit condition among the ten varieties that could be separated into two main groups. Varieties B, F, G, H and J displayed developmental delay to reach the BBCH 12 stage and were therefore identified as sensitive to this stress (**Supp. Figure 1**). In contrast, varieties A, C, D, E, and I showed a developmental time in water deficit condition not statistically different from those in well-watered condition and could therefore be classified as more tolerant to this stress (**Supp. Figure 1).** From this preliminary analysis, we selected two of them, namely the varieties KAYANNE (E) and CAPTUR (F), which exhibited, respectively, low and high sensitivity to water deficit according to their development time to reach the BBCH 12 stage (**Supp. Figure 1**).

An in-depth phenotypic analysis was then performed on 37 to 47 biological replicates from four independent experiments for both varieties in water deficit and control conditions (**Supp. Figure 2**). In control condition (80% of the FC), the thermal time for varieties KAYANNE and CAPTUR to reach the BBCH 12 stage was 344.80 and 367.74 °Cd, respectively (**Figure 1A**). In water deficit condition, this time of development to reach the BBCH 12 stage appeared to be little affected by this stress for variety KAYANNE, with an average of 377.67 °Cd, whereas it reached 478.04 °Cd for CAPTUR, indicating a significant delay in vegetative development for this second variety under water deficit condition (**Figure 1A**).

**Figure 1.**
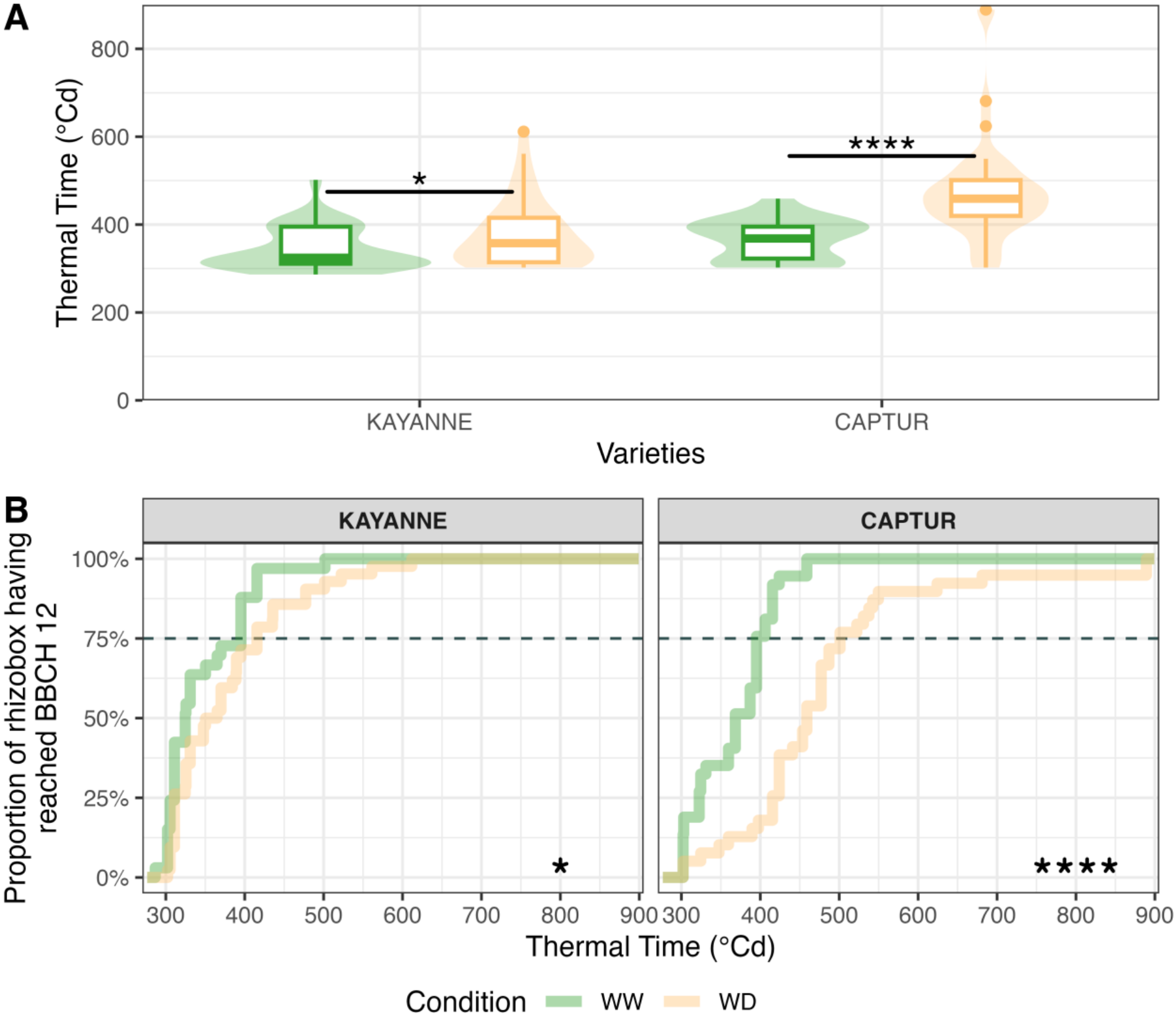
Thermal time required to reach the BBCH 12 stage for KAYANNE and CAPTUR pea varieties. Plants were grown under well-watered (WW, 80% FC) or water deficit (WD, 40% FC) conditions. **(A)** Data are displayed as box plots overlaid with violin plots, and **(B)** as cumulative proportion of plants reaching the BBCH 12 stage over thermal time (°Cd). *n* = 37-47 per condition and variety, across four independent experiments. Asterisks indicate significant differences between water conditions within each variety, based on a Kruskal–Wallis test followed by Dunn’s post hoc test with FDR correction (∗ p < 0.05; ∗∗ p < 0.01; ∗∗∗ p < 0.001; ∗∗∗∗ p < 0.0001).

To evaluate developmental kinetics beyond central tendencies (**Figure 1A**), the cumulative proportion of plantlets reaching the BBCH 12 stage was plotted over thermal time (**Figure 1B**). A 75% population threshold was selected to exclude late-developing individuals and maximize the observable contrast between WW and WD condition. For KAYANNE, the thermal time requirement to reach this threshold was 395.2 °Cd under WW and 415.5 °Cd under WD, corresponding to a 5% higher value under water stress, meaning plant required more thermal time to reach BBCH 12 stage. In contrast, CAPTUR exhibited a greater sensitivity to water stress, requiring 395.2 °Cd under WW compared to 501.1 °Cd under WD, which represents a 27% higher thermal time requirement (**Figure 1B**).

The impact of water deficit on the development of the two varieties was also studied by weighing their dry mass (DM) at harvest (BBCH 12). The results revealed that for both varieties, total, shoot, and root dry masses (DM) showed no significant differences between the WW and WD condition (**Table 1**). However, the root:shoot ratio differed significantly between the two water conditions exclusively in the CAPTUR variety, with values 15% higher under WD compared to WW condition, at this stage of development (**Table 1**).

**Table 1.**
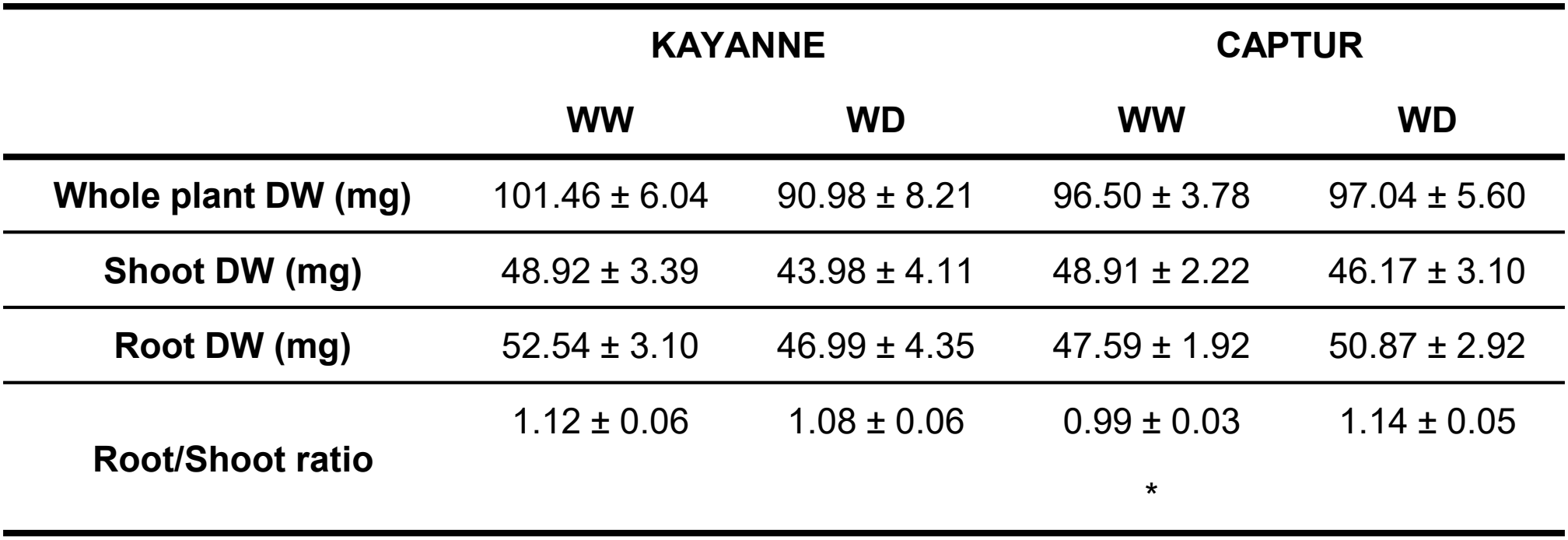
Biomass distribution of KAYANNE and CAPTUR pea varieties at the BBCH 12 stage. Plants were grown under well-watered (WW, 80% FC) or water deficit (WD, 40% FC) conditions. Values represent the mean ± standard error of the mean (SEM) for total, shoot, and root dry weight (DW, mg), as well as root-to-shoot ratio. *n* = 16-20 per condition and variety, across four independent experiments. Asterisks indicate significant differences between water conditions within each variety, based on a two-way ANOVA (factors: variety and water condition) followed by a Tukey’s HSD post hoc test (∗, p < 0.05; ∗∗, p < 0.01; ∗∗∗, p < 0.001; ∗∗∗∗, p < 0.0001).

|  | **KAYANNE** |  | **CAPTUR** |  |
|  | **WW** | **WD** | **WW** | **WD** |
|---|---|---|---|---|
| **Whole plant DW (mg)** | 101.46 ± 6.04 | 90.98 ± 8.21 | 96.50 ± 3.78 | 97.04 ± 5.60 |
| **Shoot DW (mg)** | 48.92 ± 3.39 | 43.98 ± 4.11 | 48.91 ± 2.22 | 46.17 ± 3.10 |
| **Root DW (mg)** | 52.54 ± 3.10 | 46.99 ± 4.35 | 47.59 ± 1.92 | 50.87 ± 2.92 |
| **Root/Shoot ratio** | 1.12 ± 0.06 | 1.08 ± 0.06 | 0.99 ± 0.03 | 1.14 ± 0.05 |
|  |  |  | * |  |

To characterise the physiological and molecular responses underpinning this developmental delay, daily water loss was monitored alongside the expression of stress-responsive and photosynthesis-associated marker genes (**Figure 2**). Water deficit applied at the vegetative stage had major impacts on the average daily water loss of the plants in both varieties (**Figure 2A**). Since less water is available in the soil for the plant, evaporation was limited (43% decrease) in WD in comparison to the WW condition in both varieties. In average, WW plants lost 6.8 g of water daily, whatever the variety. In WD condition, this daily loss was reduced to 3.9 g (**Figure 2A**).

**Figure 2.**
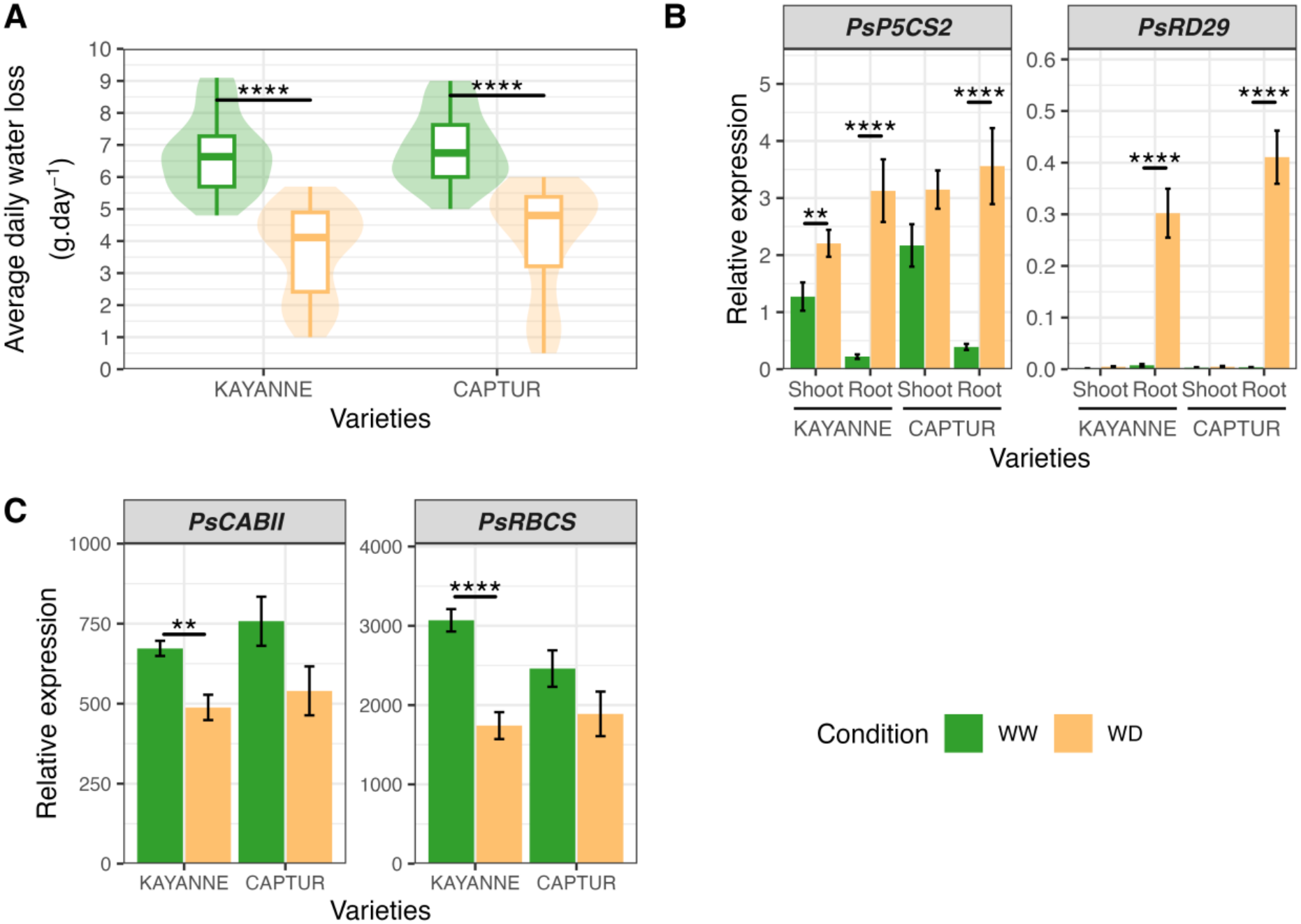
Physiological and molecular evidence of the water-stressed status for KAYANNE and CAPTUR pea varieties at the BBCH 12 stage. Plants were grown under well-watered (WW, 80% FC) or water deficit (WD, 40% FC) conditions. **(A)** Average daily water loss during growth. Data are displayed as box plots overlaid with violin plots (*n* = 37-47 per condition and variety, across four independent experiments). Relative expression of **(B)** two water stress marker genes (*PsP5CS2* and *PsRD29*) in shoots and roots, and **(C)** two photosynthesis-related genes (*PsCABII* and *PsRBCS*) in shoots. Expression levels were normalised to the reference gene *PsTFTIIA*. Bars represent the mean ± standard error of the mean (SEM) (*n* = 13-16 per condition and variety, across four independent experiments). Asterisks indicate significant differences between water conditions within each variety, based on a Kruskal–Wallis test followed by Dunn’s post hoc test with FDR correction (∗, p < 0.05; ∗∗, p < 0.01; ∗∗∗, p < 0.001; ∗∗∗∗, p < 0.0001).

To estimate the physiological status of plants at molecular scale, we also performed a transcriptional analysis by RT-qPCR on a set of marker genes for drought stress and photosynthetic activities. Evaluation of the expression of the two marker genes for water stress *PsP5CS2* (*D1-pyrroline-5-carboxylate synthetase; Psat7g240160*) and *PsRD29* (*responsive to desiccation 29*;*Psat0s2227g0040*) (Li et al., 2013; Zdunek-Zastocka et al., 2021) revealed that both varieties at the BBCH 12 developmental stage responded to water stress by up-regulating the expression of these two marker genes in their roots, and of *PsP5CS2* in aerial parts of KAYANNE (**Figure 2B**). For variety CAPTUR, only a trend towards an increased *PsP5CS2* gene expression was observed in shoots in response to water deficit. Concerning the expression of genes associated with photosynthesis, a down-regulation of *PsCABII* (*CHLOROPHYLLA/B-BINDING PROTEIN2*; *Psat7g092000*) and *PsRBCS* (*RIBULOSE BISPHOSPHATE CARBOXYLASE SMALL CHAIN*; *Psat3g205240*) genes (Lu et al., 2020) was observed in the aerial parts under water deficit condition, with a significant difference between the control and stress condition only for KAYANNE (**Figure 2C**).

### 3.2. The contrasting level of tolerance to water deficit between pea varieties is accompanied with differences in the modulation of root system architecture traits

Phenotypic analysis at an early vegetative stage revealed significantly delayed development in CAPTUR compared to KAYANNE (**Figure 1**). To verify if this contrasting sensitivity to water deficit relates to difference in root architecture, several root traits were analysed.

An in-depth study including a root system segmentation analysis was then performed on images of the root system taken at harvest (BBCH 12 stage) using the ImageJ software equipped with the SmartRoot plugin. Segmentation analysis was carried out to determine numerical parameters, each describing a feature of the root system, including the length of the primary root, the number, the total and mean length of the lateral roots (**Table 2**). In WW condition, KAYANNE and CAPTUR exhibited similar primary root lengths (24.82 cm and 29.39 cm, respectively). Under water deficit, significantly lower values were observed for both KAYANNE (20.71 cm, -16.6%) and CAPTUR (20.84 cm, -29.1%) compared to WW (**Table 2**). The number of lateral roots, their total length, and their average length were not significantly different across genotypes and water conditions (**Table 2**).

**Table 2.**
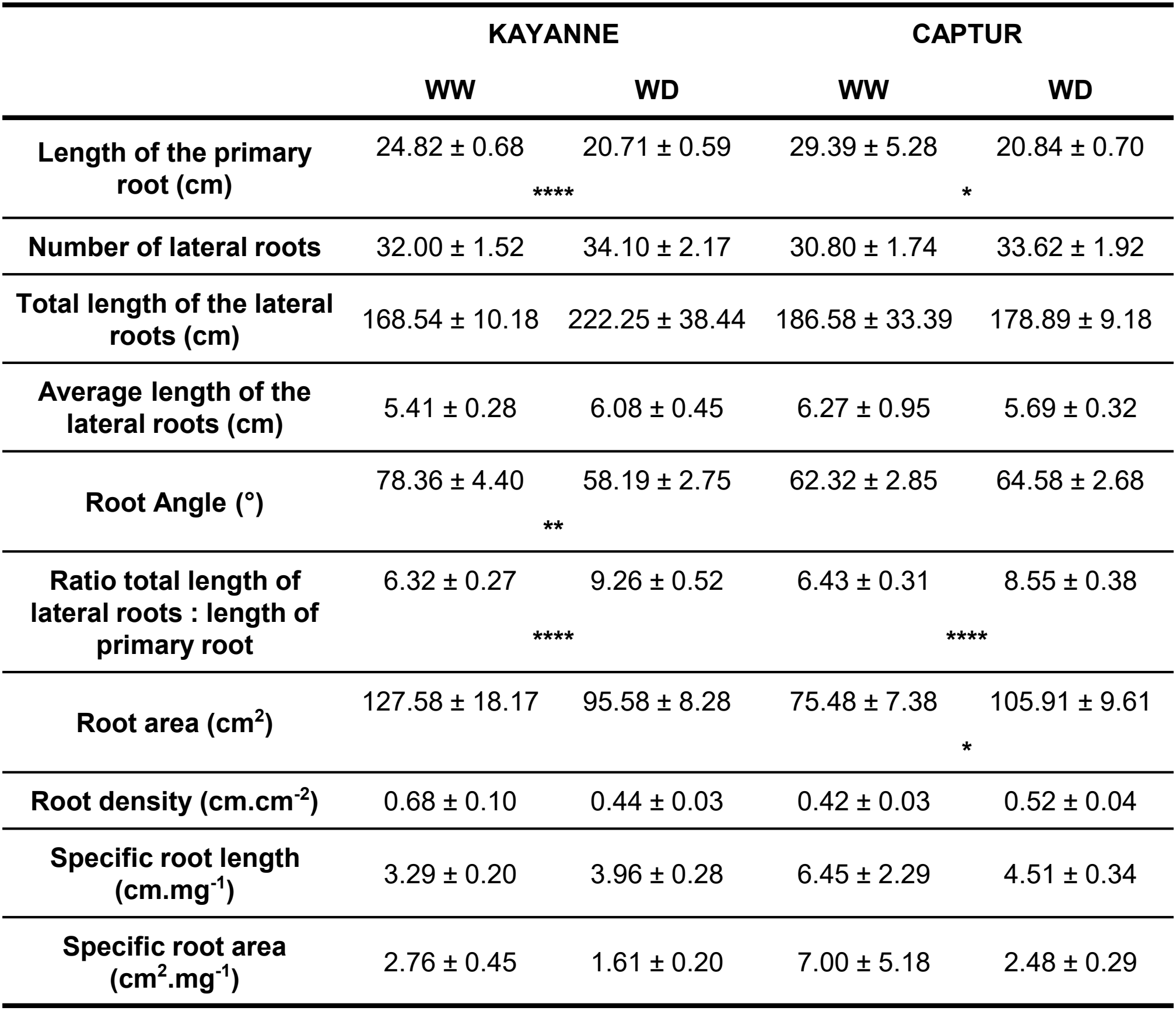
Root architecture traits of KAYANNE and CAPTUR pea varieties at the BBCH 12 stage. Plants were grown under well-watered (WW, 80% FC) or water deficit (WD, 40% FC) conditions. Values represent the mean ± standard error of the mean (SEM) for primary root length (cm), number of lateral roots, total and average lateral root length, root angle, ratio of total lateral root length to primary root length, root area, root density, specific root length, and specific root area. (*n* = 28–36 for the five first root architecture traits, *n* = 11–15 for the other parameters, across four independent experiments). For the five first parameters, asterisks indicate significant differences between water conditions within each variety, based on a two-way ANOVA (factors: variety and water condition) followed by a Tukey’s HSD post hoc test. For the other parameters, a Kruskal–Wallis test followed by Dunn’s post hoc test with FDR correction was used (∗, p < 0.05; ∗∗, p < 0.01; ∗∗∗, p < 0.001; ∗∗∗∗, p < 0.0001).

Additional root architecture traits derived from segmentation analysis included root angle, ratio of total lateral root length to primary root length, root system area, root density, specific root length, and specific root density (**Table 2**). Among these parameters, the ratio of lateral to primary root length was the trait most strongly affected by water availability, showing significantly higher values under WD than under WW condition for both varieties. Root angle was significantly lower under WD condition for KAYANNE (-25.7%) compared to WW, whereas no significant effect was observed for CAPTUR. Conversely, root system area was significantly higher under WD condition for CAPTUR only (+40.3%) relative to WW, with no significant variation detected for KAYANNE between the two conditions. Root density, specific root length, and specific root density did not differ significantly between varieties or hydric conditions.

These architectural traits provide valuable insights into genotypic responses to water deficit, but they do not fully capture the overall spatial organisation of the root system. To address this issue, root system architecture data were exported from SmartRoot as RSML files (Root System Markup Language) and processed within the R environment. This workflow enabled a 2D spatial analysis to reconstruct the mean root shape and quantify the horizontal expansion profiles of lateral roots along the primary root for each variety and water condition. The maximal horizontal expansion of lateral roots was similar in both varieties regardless of the conditions (KAYANNE: 8.82 cm in WW, 9.76 cm in WD; CAPTUR: 8.63 cm in WW, 9.99 cm in WD). However, this maximal lateral root expansion varied in depth between the two varieties: in the control condition, it was at a depth of 6.5 cm for KAYANNE and at 9 cm for CAPTUR, while in water deficit condition it was at a depth of 10 cm for KAYANNE and 14 cm for CAPTUR. In deeper soil zones, higher lateral root length was observed under water deficit for both KAYANNE and CAPTUR compared to plants in WW condition (**Figure 3**). In upper soil zones, which are most subjected to evaporation, lateral root length was lower in KAYANNE under WD condition, whereas values in CAPTUR remained similar to those under WW conditions. Altogether, these results obtained show that the shape defined by the horizontal expansions of the root systems varies between the two varieties and the two water conditions (**Figure 3**).

**Figure 3.**
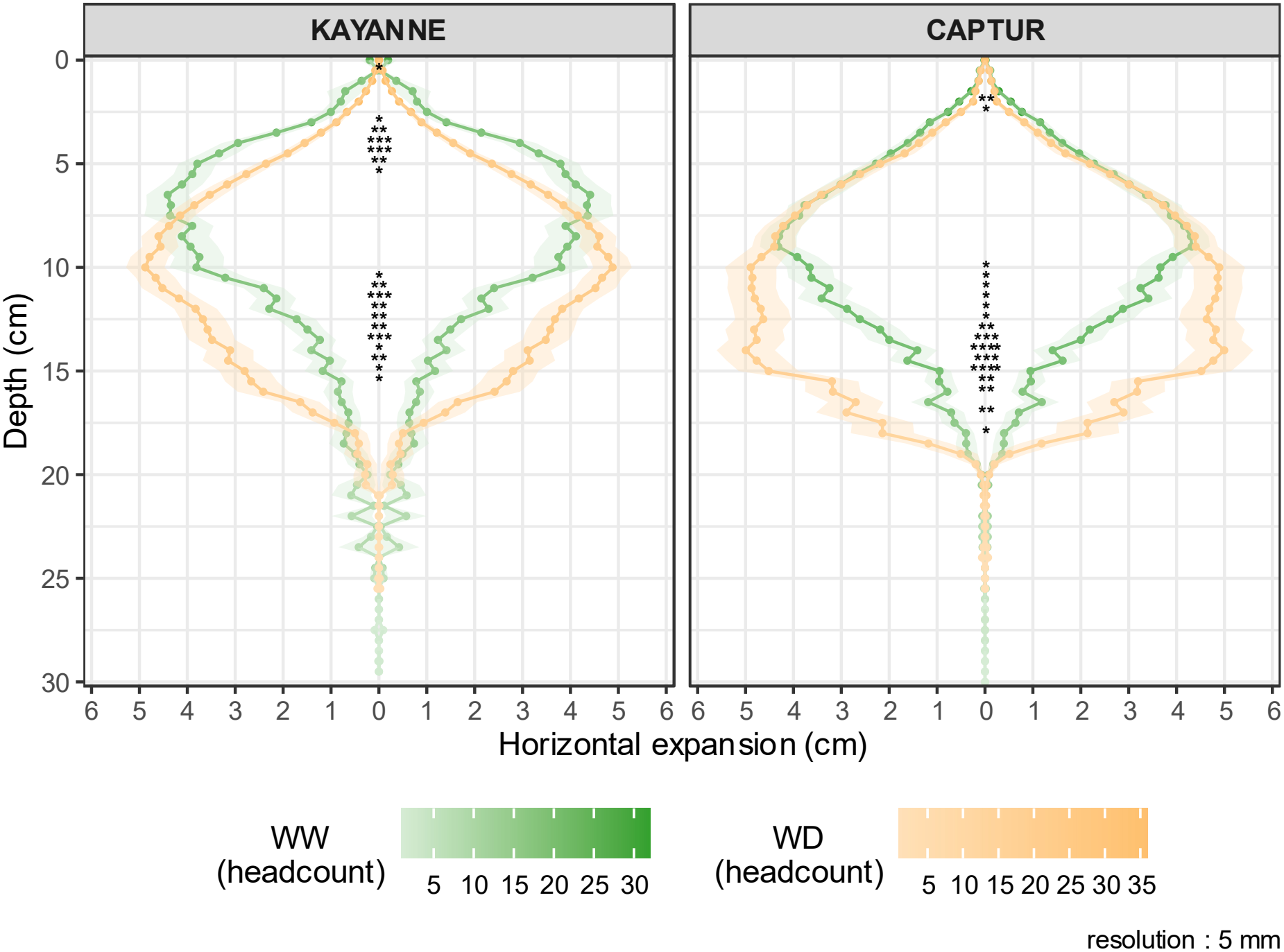
Horizontal and vertical expansion of the root system for KAYANNE and CAPTUR pea varieties at the BBCH 12 stage. Plants were grown under well-watered (WW, 80% FC) or water deficit (WD, 40% FC) conditions. Points and lines represent means, and error ribbons represent mean ± standard error of the mean (SEM). Line and point transparency reflects the varying number of individuals sampled at each depth section (5 mm resolution; *n* = 28-36 per condition and variety, across four independent experiments). Asterisks indicate significant differences between water conditions at a given depth within each variety, based on a Kruskal–Wallis test followed by Dunn’s post hoc test (∗, p < 0.05; ∗∗, p < 0.01; ∗∗∗, p < 0.001; ∗∗∗∗, p < 0.0001).

### 3.3. The varieties are differentially impacted by water deficit during the reproductive stage

To evaluate whether the contrasted responses to water deficit observed between CAPTUR and KAYANNE at the BBCH 12 stage persisted at later developmental stages, a second experiment was conducted in pots. In this setup, a water deficit treatment was applied during the reproductive stage. During the vegetative stage, all plants were maintained under WW conditions, revealing a faster leaf node production in CAPTUR than in KAYANNE (**Figure 4A**). Therefore, phyllochron (rate of phytomer appearance) values, calculated using a linear mixed model (Cf. Section 2.4), were lower in CAPTUR (54.05 °Cd.node^-1^) than in KAYANNE (57.47 °Cd.node^-1^; **Figure 4A**).

**Figure 4.**
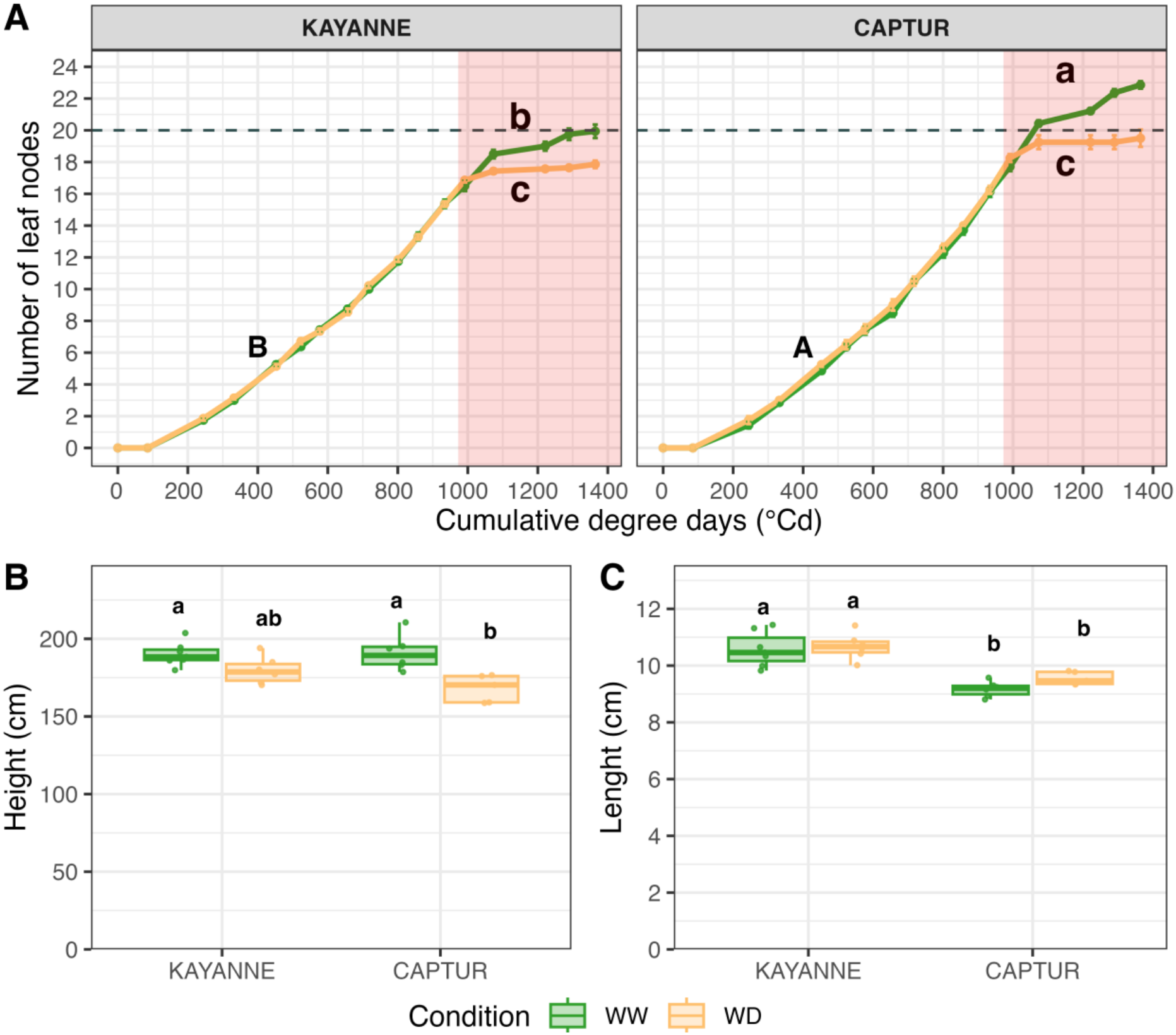
Phenotypic impact of water deficit applied at the reproductive stage in KAYANNE and CAPTUR pea varieties. Plants were grown under well-watered (WW, 80% FC) or water deficit (WD, 40% FC) conditions, with water deficit applied at the reproductive stage (BBCH 60). **(A)** Leaf node number over cumulative thermal time (°Cd) after sowing. The red shaded area indicates the approximate period of water deficit application, reflecting variability in flowering time among plants. The horizontal dashed line at 20 leaf nodes provides a visual reference. Values represent means ± standard error of mean (SEM). **(B)** Plant height at 19 days after pollination (DAP). **(C)** Average internode length of plants at 19 JAP. For panels B and C, data are displayed as box plots with overlaid individual points (*n* = 5–8 per condition and variety). For panel A, different letters indicate significant differences in leaf node production rates across varieties and water conditions according to Tukey’s HSD test (p < 0.05) following linear mixed-effects models. Uppercase letters denote differences during the vegetative phase (<1000 °Cd); lowercase letters denote differences during the reproductive phase (>1000 °Cd). For panels B and C, different letters indicate significant differences between groups based on a two-way ANOVA (factors: variety and water condition) followed by Tukey’s post hoc test.

From the onset of pollination of the first flower, a water deficit was imposed on a subset of plants while control plants were maintained under WW conditions, and reproductive development was monitored. During the reproductive stage under WW condition, leaf node production remained faster in CAPTUR than in KAYANNE, with phyllochron values reaching 115.65 and 191.20 °Cd.node⁻¹, respectively. In contrast, water deficit (WD) completely stopped node production in both varieties (**Figure 4A**). At harvest under WW condition, the mean number of leaf nodes per plant was higher in CAPTUR (22.86) than in KAYANNE (19.94; **Figure 4A**). Under WD condition, final node numbers were significantly lower compared to WW for both varieties, reaching 19.50 in CAPTUR and 17.86 in KAYANNE. At the end of the experiment, following 19 days of water deficit, plant heights were measured (**Figure 4B**). In WW condition, the average plant height was 190.08 cm and 191.05 cm respectively for KAYANNE and CAPTUR varieties. Under WD condition, all the plants were significantly shorter than those under WW condition, with average heights of 179.73 cm and 168.14 cm respectively, for KAYANNE and CAPTUR varieties (**Figure 4B**). Water deficit thus resulted in a reduction in plant height of 5 and 12% (i.e. 10.3 to 22.9 cm) for KAYANNE and CAPTUR, respectively, compared with WW plants. Statistical analysis indicates that this difference is significative only for CAPTUR. Additionally, mean internode lengths were also evaluated (**Figure 4C**). Internodes were significantly longer in KAYANNE than in CAPTUR, regardless of the water condition. Across all conditions, average internode lengths reached 10.62 cm and 9.34 cm for KAYANNE and CAPTUR, respectively, showing a 13.6% greater value in KAYANNE compared to CAPTUR (**Figure 4C**).

Water status of plants was estimated at physiological and molecular levels. After 19 days of drought, daily water loss, soil volumetric water content, and stomatal conductance were consistently lower in WD plants than in WW plants for both varieties (**Figure 5A-B-C**), which decreased by ∼65%, ∼77%, and ∼90%, respectively. None of the three parameters differed significantly between varieties.

**Figure 5.**
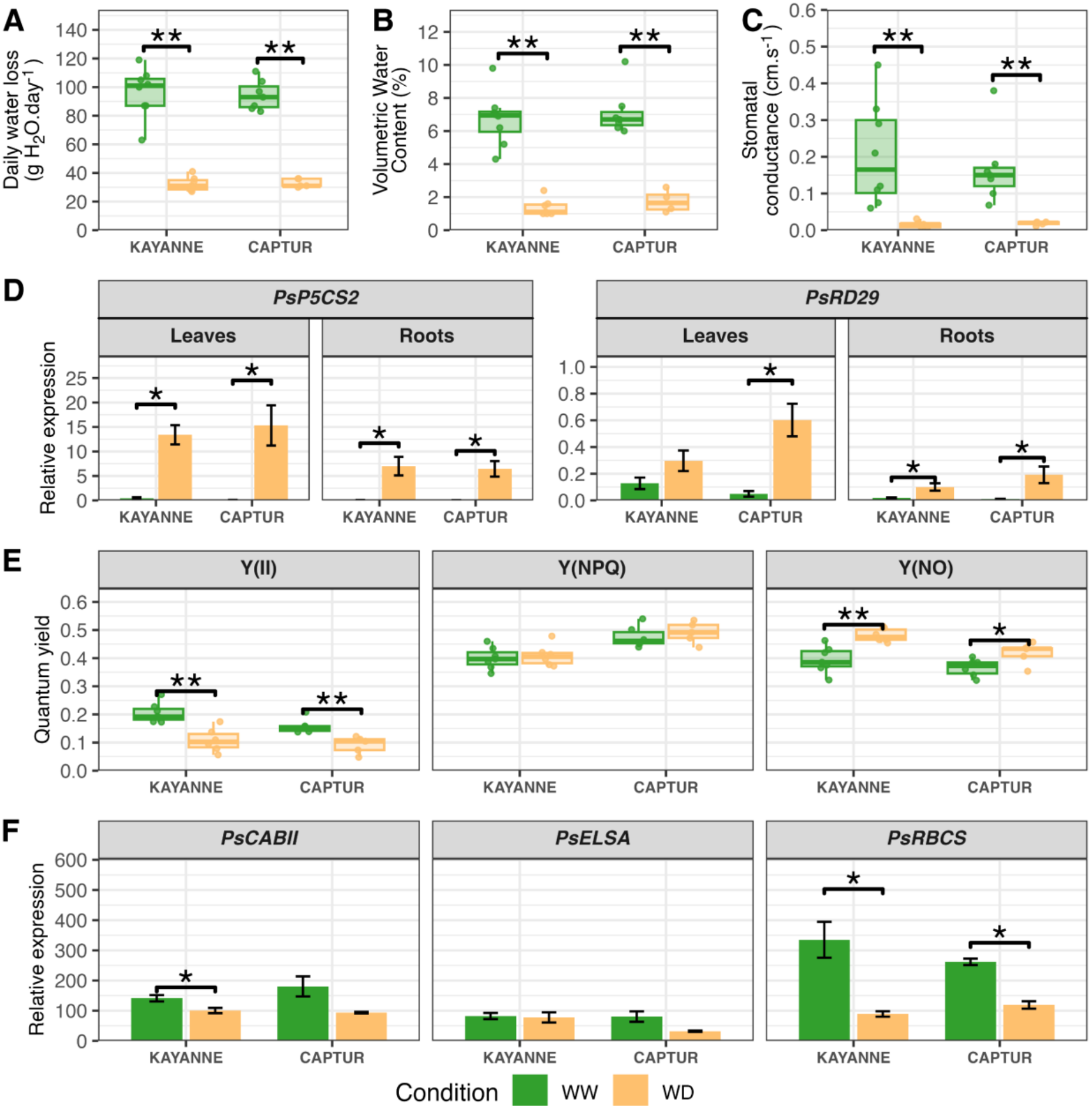
Physiological and molecular impacts of water deficit applied at the reproductive stage in KAYANNE and CAPTUR pea varieties. Plants were grown under well-watered (WW, 80% FC) or water deficit (WD, 40% FC) conditions initiated at the reproductive stage (BBCH 60). All measurements were performed 19 days after pollination (DAP), prior to harvest. **(A)** Daily water loss (g H₂O.day^-1^). **(B)** Volumetric water content (VWC, %). **(C)** Stomatal conductance (cm.s^-1^) and **(D)** Relative expression levels of water stress marker genes (*PsP5CS2* and *PsRD29*) in leaves and roots. **(E)** chlorophyll fluorescence parameters measured on the abaxial side of the last mature vegetative stipule. Fluorescence parameters include the effective quantum yield of PSII (Y(II)), regulated energy dissipation quantum yield (Y(NPQ)), and non-regulated energy dissipation quantum yield (Y(NO)). **(F)** Relative expression levels of photosynthesis-related genes (*PsCABII*, *PsELSA* and *PsRBCS*) in leaves. Gene expression levels were normalised using the reference gene *PsTFTIIA*. Data are displayed as box plots with overlaid individual points (*n* = 3—8 per condition and variety). Asterisks indicate significant differences between water conditions within each variety, based on a Kruskal–Wallis test followed by Dunn’s post hoc test with FDR correction (∗, p < 0.05; ∗∗, p < 0.01).

Transcriptional analysis of drought-responsive marker genes (**Figure 5D**) showed significant upregulation of both *PsP5CS2* and *PsRD29* in leaves and roots of WD plants compared with WW controls in both varieties (p < 0.05 in all comparisons), confirming molecular response to drought stress. Chlorophyll fluorescence parameters (**Figure 5E**) confirmed impaired photosynthetic function under WD for both varieties: Y(II) decreased by ∼44%, while Y(NO) increased by ∼18%, indicating a shift toward unregulated energy dissipation. Y(NPQ) was not significantly affected. No variety effect was detected for any parameter. At the molecular level, expression of photosynthesis-associated genes (**Figure 5F**) *PsCABII* and *PsRBCS* was significantly reduced under WD. On the other hand, expression of *PsELSA (EARLY LEAF SENESCENCE ABUNDANT CYSTEINE PROTEASE GENE)*, a marker of leaf senescence (Gallardo et al., 2019; Pic et al., 2002), did not vary significantly between the two experimental conditions. These physiological and molecular responses confirmed the effective establishment of a physiological water stress response in both varieties without senescence induction. To further evaluate the impact of this deficit, reproductive development was monitored over a 19-day water stress period initiated at the pollination of the first flower. During this period, three categories of reproductive organs were identified: aborted flowers that did not develop into pods, immature pods that did not reach the FSSA (final stage of seed abortion), and mature pods that had passed this stage. All values are expressed as percentages of the total number of reproductive nodes (**Figure 6A**).

**Figure 6.**
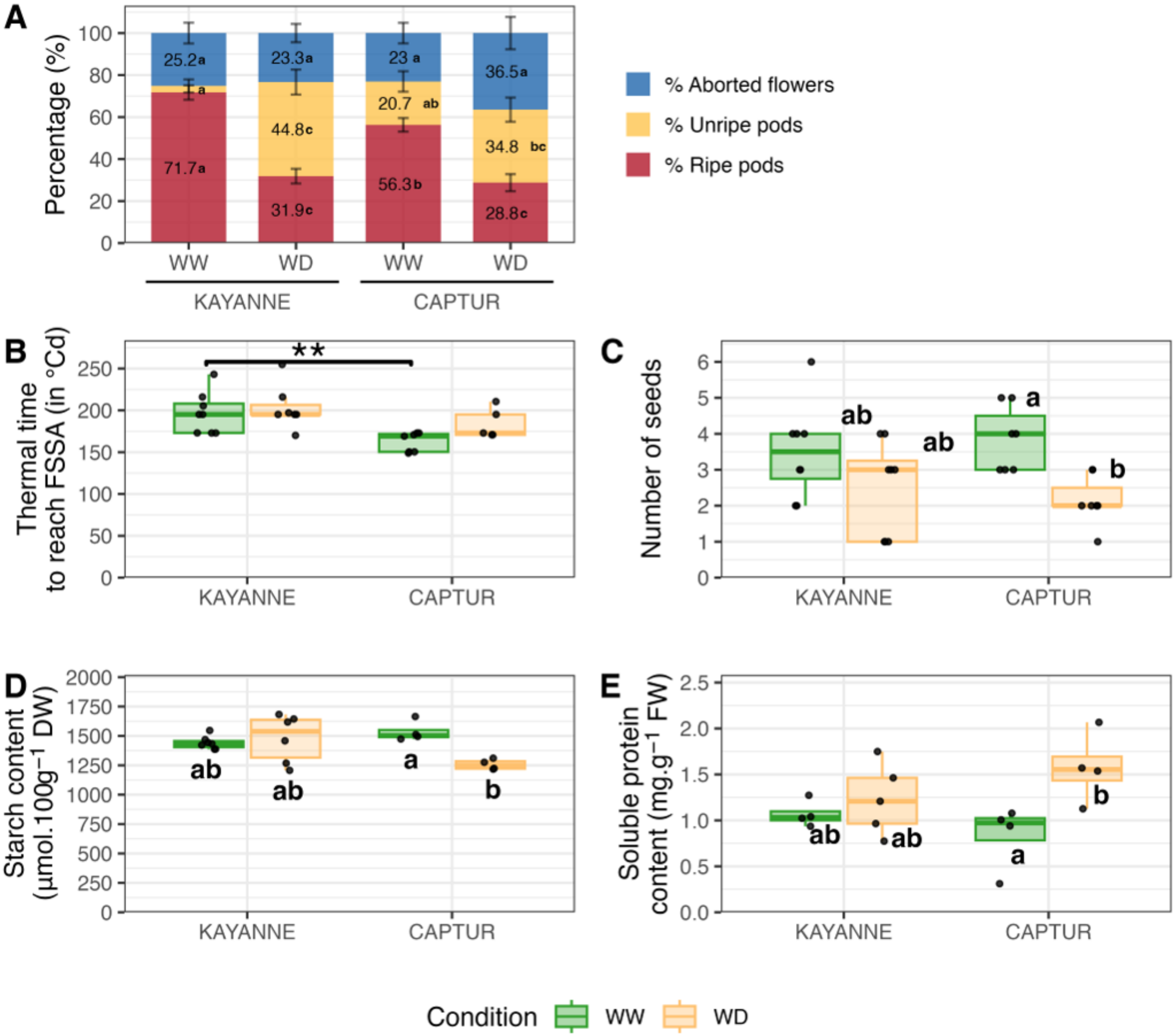
Quantitative and qualitative impact of water deficit applied at the reproductive stage on seed production in KAYANNE and CAPTUR pea varieties. Plants were grown under well-watered (WW, 80% FC) or water deficit (WD, 40% FC) conditions applied at the reproductive stage (BBCH 60). All measurements were performed at harvest (19 DAP). **(A)** Proportions of aborted flowers, unripe pods, and ripe pods relative to the total number of reproductive nodes per plant, assessed at harvest. Pod developmental status was defined based on the final stage in seed abortion (FSSA). **(B)** Thermal time to reach FSSA for the first fruiting node. **(C)** Total number of viable seeds produced by the first pod of the first fruiting node (N1). **(D)** Starch content (enzymatic assay) and **(E)** soluble protein content (Bradford assay) in seeds from the first reproductive node (µmol·100 g^-1^ DW). For panel A, values represent means ± standard error of mean (SEM). For panels B to E, data are displayed as box plots with overlaid individual points (*n* = 4—8 per condition and variety). For panel B, asterisks indicate significant differences between water conditions within each variety, based on a Kruskal–Wallis test followed by Dunn’s post hoc test with FDR correction (∗, p < 0.05; ∗∗, p < 0.01). For panels A, C, D and E, different letters indicate significant differences among groups based on a two-way ANOVA (factors: variety and water condition) followed by Tukey’s post hoc test.

The proportion of aborted flowers in WW condition was similar for both varieties, respectively 25.2% and 23.0% for KAYANNE and CAPTUR (**Figure 6A**). In WD condition, these proportion were only altered for CAPTUR, with a total of 36.5% of aborted flowers. For unripe pods, under WW condition, the proportions were 3.1% for KAYANNE and 20.7% for CAPTUR. Under WD, a higher value compared to WW was observed exclusively for KAYANNE, reaching 44.8%, whereas no significant variation was reported for CAPTUR (34.8%). Following ANOVA’s results, while no significant effect between varieties was detected, a significant main effect of water condition and a significant interaction effect between varieties and hydric conditions were observed. Finally, the percentage of ripe pods under WW condition was higher for KAYANNE (71.7%) than CAPTUR (56.3%). Under WD, lower values were observed compared to WW for both varieties (31.9% for KAYANNE and 28.8% for CAPTUR), driven by a highly significant water condition effect and without any interaction effect.

Since water deficit was initiated at pollination of the first flower on the first reproductive node, development of the resulting pod (N1 pod) occurred under continuous water deficit, spanning from embryogenesis through seed filling. Analyses were therefore focused specifically on N1 pods to assess the impact of stress on pod development. The thermal time required for the N1 pods to reach the FSSA (**Figure 6B**) was not affected significantly by water conditions for either of the two varieties. However, under WW condition, the N1 pod of CAPTUR plants developed significantly faster than those of the KAYANNE variety, with a 17% mean difference. In contrast, the number of viable seeds in the first N1 pods was significantly lower under water deficit compared to WW exclusively in CAPTUR plants (**Figure 6C**), indicating a higher seed abortion rate. The mean proportion of seed loss between WW and WD conditions reached 44.4% in CAPTUR, compared with 28.6% in KAYANNE. Lastly, N1 pods seed composition was also affected by water conditions. For seeds harvested from the N1 pods of KAYANNE plants, no significant differences were observed in starch or soluble protein contents between water conditions (**Figure 6D-E**). In contrast, for CAPTUR plants, the starch content of seeds under WD was 18% lower than under WW condition, whereas the soluble protein content was 89% higher.

## 4. DISCUSSION

### 4.1 Screening of pea varieties in rhizobox system identifies root traits associated with contrasting level of tolerance to water deficit

Water deficit can affect spring pea during flowering and seed filling, which are critical stages in their development, resulting in highly irregular yields (Guilioni et al., 2003). It can also affect the early vegetative stages, making it difficult for the crop to recover. Since roots are essential for acquiring water and nutrients in soil, understanding drought tolerance mechanisms requires a better knowledge of how root architecture functions (Morin et al., 2022b). To date, there have been limited efforts towards developing novel varieties with an improved root system in pea breeding (Ye et al., 2018). A large number of studies carried out on different plant species, including *Arabidopsis thaliana* plants growing in rhizobox (Durand et al., 2016) have shown an impact of water stress on root:shoot ratios (Kou et al., 2022). However, such studies are usually made after an identical duration of stress exposure (VanBuren et al., 2026), which confounds the effect of the stress with differences in developmental stage. In the present study, sampling at a fixed developmental stage (BBCH 12; Weber and Bleiholder, 1990), rather than after a fixed exposure time, made it possible to separate these two effects and highlight responses specific to water deficit. At this stage, water deficit did not affect shoot or root dry biomass in either variety, and the root:shoot ratio increased only in CAPTUR (**Table 1**). By contrast, water deficit delayed the time required to reach BBCH 12 in half of the ten varieties screened (**Supp. Figure 1**), with a marked delay in CAPTUR but none in KAYANNE (**Figure 1**). Water deficit would therefore primarily slow development, possibly through reduced cell turgor limiting growth (Farooq et al., 2009), and biomass differences reported at equal exposure time may partly reflect this delay rather than a change in carbon allocation.

Roots adapt architecturally to water deficit (Karlova et al., 2021), but responses differ between species and even between varieties of the same species (Baigorri et al., 1999; McPhee, 2005). Lateral roots are reduced in *A. thaliana* (Durand et al., 2016) but promoted in rice (Hazman and Brown, 2018), and drought tolerance is often associated with deeper rooting (Padilla and Pugnaire, 2007). In pea at BBCH 12, water deficit shortened the primary root in both varieties, without affecting lateral root length or root density (**Table 2**). The two varieties nevertheless differed in how their root system was modified (**Figure 3**). In KAYANNE, root area was unchanged, but the root angle decreased by 25.7%, indicating a more vertical root system, with lateral roots located deeper and less abundant in the upper, evaporation-prone soil layers, its roots being redistributed towards wetter soil. In CAPTUR, the root angle was unchanged and upper-layer lateral roots were maintained, while root area increased by 40.2% together with a higher root-to-shoot ratio (**Table 1**), hence its root system expanded rather than being redistributed.

In both cases, these adjustments presumably serve the same function, sustaining water uptake under limited water availability, as rooting depth and root system size are central determinants of water uptake in grain legumes (Ye et al., 2018). However, KAYANNE achieves this without additional root investment, by steepening its root system towards the wettest layers (Xiong et al., 2025). This may explain why KAYANNE maintained its developmental time to reach BBCH 12 under WD, whereas CAPTUR was delayed. This agrees with studies performed on cotton that revealed genotypic variation in root plasticity determines drought resilience (Guo et al., 2024; Zhang et al., 2023), but the strategy differs: drought-tolerant cotton cultivars rely on deeper rooting and longer lateral roots (Guo et al., 2024), whereas none of the pea varieties analysed in our study displayed longer lateral roots or deeper rooting. This may reflect the classically shallow root system of pea (Munier-Jolain and Carrouée, 2010), which leaves the orientation of lateral roots as the main lever to reach wetter layers. Conversely, the larger root area of CAPTUR did not prevent its developmental delay under WD, suggesting that expanding the explored soil area is not sufficient to confer resilience in this variety. Hence, targeted spatial reorganisation towards deeper, wetter soil layers may represents a more efficient mechanism than developing a larger root system in pea. Whether this holds beyond these two varieties remains to be tested.

### 4.2 Water stress during the reproductive stage differentially impact the varieties KAYANNE and CAPTUR

Building on this early-stage assessment in the rhizobox, plants were grown up to the seed-filling stage in order to evaluate whether this resilience translates into contrasting reproductive performance under water deficit. For plants cultivated in this system, physiological markers confirmed the effective establishment of water stress during the reproductive stage. This confirmed the effective application of the water deficit regime, providing a valid basis for interpreting the phenotypic and seed-production parameters reported below.

In both varieties, measurements of daily water loss and volumetric water content (VWC; **Figure 5A–B**) confirmed that a substantial water deficit was established during the experiment. This led to an almost complete closure of the stomata (**Figure 5C**), a mechanism for limiting water loss that has been extensively documented in stressed peas (Agurla et al., 2018; Puli et al., 2016). By limiting CO₂ uptake, this stomatal closure exposes the photosynthetic apparatus to a risk of photoinhibition, manifested by a decrease in the quantum yield of photosystem II (Y(II)) and a concomitant increase in unregulated dissipation (Y(NO)), indicating that photoprotection capacities have been exceeded (**Figure 5E**; Tiwari et al., 2021). This alteration is consistent with the transcriptional repression of *PsCABII* and *PsRBCS* observed in both varieties (**Figure 5F**), a finding similar to that described in tomato (Bartholomew et al., 1991). The lack of variation in the expression of *PsELSA*, a marker of leaf senescence (Gallardo et al., 2019; Pic et al., 2002), indicates that this photo-oxidative stress has not yet triggered an active senescence programme in the F_N-1_ leaf at this stage.

The strong induction of the expression of *PsP5CS2* and *PsRD29* in root and leaf tissues indicates a clear and systemic molecular response to water deficit (**Figure 5D**). Induction of the expression of *PsP5CS2*, which is involved in proline biosynthesis, is consistent with the initiation of an osmotic adjustment, a mechanism previously reported in peas subjected to water stress (Lahuta et al., 2022; Blum, 2017; Sánchez et al., 1998). No marked differences between the two varieties were detected across all these physiological and molecular parameters. The impairment of the photosynthetic apparatus and the osmotic response point towards a probable reduction in net carbon assimilation (Morin et al., 2023) and a reallocation of resources at the expense of growth and reproduction (Braidwood et al., 2014).

In addition to these physiological adjustments, water stress altered shoot structural development during the reproductive stage, highlighting contrasting varietal responses. Under WW conditions, CAPTUR displayed a higher leaf node production rate paired with shorter internodes, leading to a height comparable to KAYANNE alongside a higher leaf node density per unit of stem length (**Figure 4**). Such traits under WW conditions align with the characteristics of a modern elite cultivar, although this phenotypic profile appears less stable under fluctuating water conditions.

Under water deficit, leaf node production almost completely ceased in both varieties, yet this arrest was more pronounced in CAPTUR, which exhibited a significantly lower plant height relative to KAYANNE. These responses point to a higher developmental stability in KAYANNE under water deficit. This vegetative growth arrest is classically attributed to the loss of turgor pressure required for cell elongation (Anjum et al., 2017; Braidwood et al., 2014; Karataş et al., 2014; Pandey et al., 2023). The more limited height reduction in KAYANNE thus suggests a greater capacity to sustain turgor-dependent cell expansion under water-limiting conditions.

These contrasting shoot growth dynamics were paralleled by distinct carbon allocation strategies toward reproductive sinks. Although both cultivars reached a comparable number of mature pods (**Figure 6A**), they did so through different kinetics of organ abscission. In CAPTUR, floral and pod abscission were high even under WW conditions and further increased under water deficit, indicating that water restriction affects reproductive organs from flowering onward, through flower abscission (**Figure 6A**). In contrast, KAYANNE maintained a low and stable rate of floral abscission regardless of water condition, with abscission increasing only at the pod stage under water stress. This pattern is consistent with a strategy of resource conservation over potential sink capacity: KAYANNE retains a large pool of reproductive organs early on, then adjusts sink number to available supply through late pod abortion when water becomes limiting (Turc and Tardieu, 2018). These results thus point to contrasting windows of sensitivity to water stress, from flower development onward in CAPTUR and during pod development in KAYANNE, and underline distinct carbon allocation strategies in source–sink regulation under abiotic stress (Morin et al., 2022a; Morin et al., 2022b; Shrestha et al., 2006; Zhang et al., 2010).

While pod and flower abscission were assessed at the whole-plant level, a finer-scale comparisons of pod development required a single, developmentally consistent reference position. Only the first pod set at the first reproductive node reached complete seed development in every individual, regardless of genotype or water availability. Because pods formed at higher nodes displayed marked developmental heterogeneity, this first pod was selected as the reference position for all subsequent analyses of developmental timing and seed composition. Indeed, under water-limiting conditions, carbon partitioning in pea prioritises earlier-formed basal pods at the expense of upper reproductive nodes (Klimek-Kopyra et al., 2017; Morin et al., 2022b). At this reference position, the thermal time required for the pod to reach FSSA was shorter in CAPTUR than in KAYANNE, regardless of water conditions (**Figure 6B**). This faster time to reach FSSA is consistent with the higher rate of leaf node production previously observed in CAPTUR and indicates that this genotype has an intrinsically higher developmental rate. This accelerated developmental pace in CAPTUR relative to KAYANNE likely reflects the genetic gain achieved through legume breeding, which specifically targets the optimisation of developmental dynamics and phenology (Singh et al., 2022).

Water stress during seed development induced contrasting responses in seed set within the first pod between varieties. While KAYANNE maintained a stable seed number per pod across water conditions, CAPTUR showed a significant reduction under water deficit (**Figure 6C**). This reduction is consistent with documented legume responses to drought (Farooq et al., 2016; Morin et al., 2023) and likely connects to the elevated rates of flower and pod abscission recorded in CAPTUR, which reflected a higher overall abortion rate of reproductive structures.

Seed composition showed a genotype-dependent response to water deficit. In KAYANNE, starch and soluble protein contents remained roughly comparable between water conditions. In CAPTUR, WD plants showed a significantly lower starch content and higher soluble protein content than WW plants. This is consistent with the general effect of water deficit on seed composition in food legumes (Farooq et al., 2018) and with the variety-dependent metabolic response to water deficit reported in pea (Leonova et al., 2020, 2026).

These results nevertheless carry two limitations. First, analyses were performed on immature seeds harvested at 19 DAP and therefore capture a transient stage of seed filling. Reserve accumulation follows dynamic, genotype- and stage-dependent kinetics, as described in soybean (Saldivar et al., 2011). Therefore, the measured differences may reflect an altered filling trajectory rather than a definitive change in seed composition. Second, only soluble proteins were quantified, which does not allow inferring changes in the total storage protein pool (Grossmann, 2024). This fraction may instead be indicative of stress-related metabolic adjustments (Leonova et al., 2026). These limitations preclude conclusions about the final seed quality, but not about the genotypic contrast. At the same reference position and under the same stress duration, the seed set and composition remained stable in KAYANNE, whereas both were affected in CAPTUR. Whichever mechanism underlies it, this contrast supports a greater relative tolerance of KAYANNE and a greater sensitivity of CAPTUR to water deficit during seed development, in line with their contrasting developmental stability.

### 4.3 Contrasted level of tolerance to water deficit are associated with variation in developmental responses among varieties

In this study, the difference between KAYANNE and CAPTUR varieties does not appear to lie in their physiological perception of water stress, but rather in the subsequent developmental responses. For KAYANNE, the time required to reach BBCH 12 is barely affected by different water regime in rhizoboxes. In contrast, for CAPTUR, water stress caused a significant delay (Figure 1). In KAYANNE, this developmental stability coincides with a remodelling of the root system architecture that is more suited to WD condition (**Figure 3**). It is characterised by prioritising root development to explore soil horizons likely to display higher water availability (Kaur et al., 2026). This developmental and architectural divergence is, however, not associated with any difference in the physiological perception of water stress: the average daily water loss and the expression profiles of genes associated with water stress and photosynthesis — the only physiological parameters measured at this stage — did not differ between KAYANNE and CAPTUR (**Figure 2**). The distinction between genotypes therefore occurs, from BBCH 12 onwards, downstream of water stress perception. The adaptive value of this type of juvenile root plasticity is consistent with the review of Kumar et al. (2021), which establishes, in several grain legumes including peas, a positive correlation between early root traits — density, insertion angle, branching — and the maintained yield under conditions of terminal water deficit. Furthermore, Rodríguez-Maribona et al. (1992) demonstrated that the osmotic adjustment capacities of pea seedlings (35 days old) are strongly correlated with grain yield obtained in the field under WD condition. This supports the idea that a trait established early can directly influence the genotype’s performance at a later phenological stage. These findings suggest that, in KAYANNE, maintaining the rate of development and optimising root expansion from the BBCH 12 stage onwards are key factors in promoting adaptability to drought conditions.

At both developmental stages, measured physiological indicators revealed a stress impact of comparable intensity in KAYANNE and CAPTUR, with no marked difference between genotypes. During the early stage, daily water loss and gene expression profiles associated with water stress and photosynthesis showed similar responses across genotypes (**Figure 2**). During the reproductive stage, this convergence persisted across an expanded set of physiological measurements (**Figure 5**), including daily water loss, volumetric water content, stomatal opening, effective quantum yield of photosystems, and marker gene expression. Despite this convergence in physiological responses, a divergence emerged in yield components. Specifically, the lower production of viable seeds under drought conditions (**Figure 6C**), although present in both genotypes, remained far less pronounced in KAYANNE, which also exhibited greater plasticity in reproductive organ development through flower and pod abscission (**Figure 6A**). This decoupling between physiological sensitivity and seed productivity indicates that tolerance determinants do not stem from lower sensitivity to water stress, but rather from a subsequent capacity to reallocate available resources toward reproductive structures. The higher stability of KAYANNE under drought conditions aligns with the findings of a previous comparative study on pea genotypes performed by Couchoud et al, (2020). This study also identified KAYANNE as being more tolerant to water deficit than a contrasting genotype, mainly attributed to distinct nitrogen metabolism regulation during stress and recovery.

This interpretation is consistent with findings in *Phaseolus vulgaris* (Acosta-Gallegos and Adams, 1991), where yield stability under drought was attributed to seedling vigour and remobilisation capacity rather than to the magnitude of the physiological response. Similarly, studies in soybean demonstrated that yield sensitivity to water deficit is determined by traits established as early as the vegetative stage (Peirone et al., 2018). In agreement with these observations, evaluation at the early stage revealed contrasting responses to water deficit, with KAYANNE subsequently displaying higher seed production at the reproductive stage. Beyond seed yield maintenance, potential impacts on seed quality, including starch and soluble protein contents, were also evaluated.

Maintaining starch and soluble protein contents in viable seeds close to well-watered levels in KAYANNE under drought conditions, in contrast to the modification observed in CAPTUR (**Figure 6D–E**), reflects the preservation of a qualitatively stable grain filling process despite water constraints. This biochemical stability can be interpreted as reflecting a trade-off between growth limitation and the safeguarding of reproductive organs. A parallel can be drawn with the work of Jin et al. (2019) in soybeans, who showed that the yield advantage of modern cultivars in drought-exposed environments does not stem primarily from superior water use efficiency, but from a significantly higher harvest index, combined with more efficient translocation of assimilates to the seeds. The biochemical stability of KAYANNE seeds could thus reflect a prioritised and efficient allocation of available assimilates to the reproductive organs, consistent with the conservative resource management strategy observed at the BBCH 12 stage within the root system. Ultimately, these findings highlight that improving drought tolerance in legume crops requires shifting breeding strategies beyond immediate physiological sensitivity towards early-stage root trait plasticity and post-anthesis resource allocation efficiency.

### 4.4 Overcoming methodological locks: contributions from machine learning (ML) and algorithmic root traits (ART)

Taken together, these results highlight the relevance of early-stage characterisation of root architecture for predicting tolerance to water stress during the reproductive stage. However, manual characterisation of root systems in rhizoboxes is delicate and time-consuming, which limits the number of genotypes that can be screened. Machine learning could remove this bottleneck. As a first step, RootNav 2.0 (Yasrab et al., 2019), a convolutional neural network initially trained on annotated root images of other species (e.g., wheat, *Arabidopsis thaliana*, rapeseed), was tested on pea rhizobox images (**Figure 7**). Without adaptation, the model fails to capture the complete root system, missing numerous roots and exhibiting poor structural continuity, particularly regarding lateral roots disconnected from the primary axis (**Figure 7C**). Following fine-tuning on 503 rhizoboxes images manually annotated with SmartRoot (RSML files; **Figure 7B**), performance improves markedly: the detection rate increases, and structural coherence across the root network is improved, although the low contrast between soil and roots still limits accuracy (**Figure 7D**). Furthermore, this strategy has a cost: annotating these 503 images required between one and two hours of manual work for each image, and this process would need to be repeated for each new species, growth system, or imaging setup. Fine-tuning therefore improves accuracy but does not, on its own, remove the manual bottleneck. Approaches that are robust to variations in species and acquisition conditions are needed.

**Figure 7.**
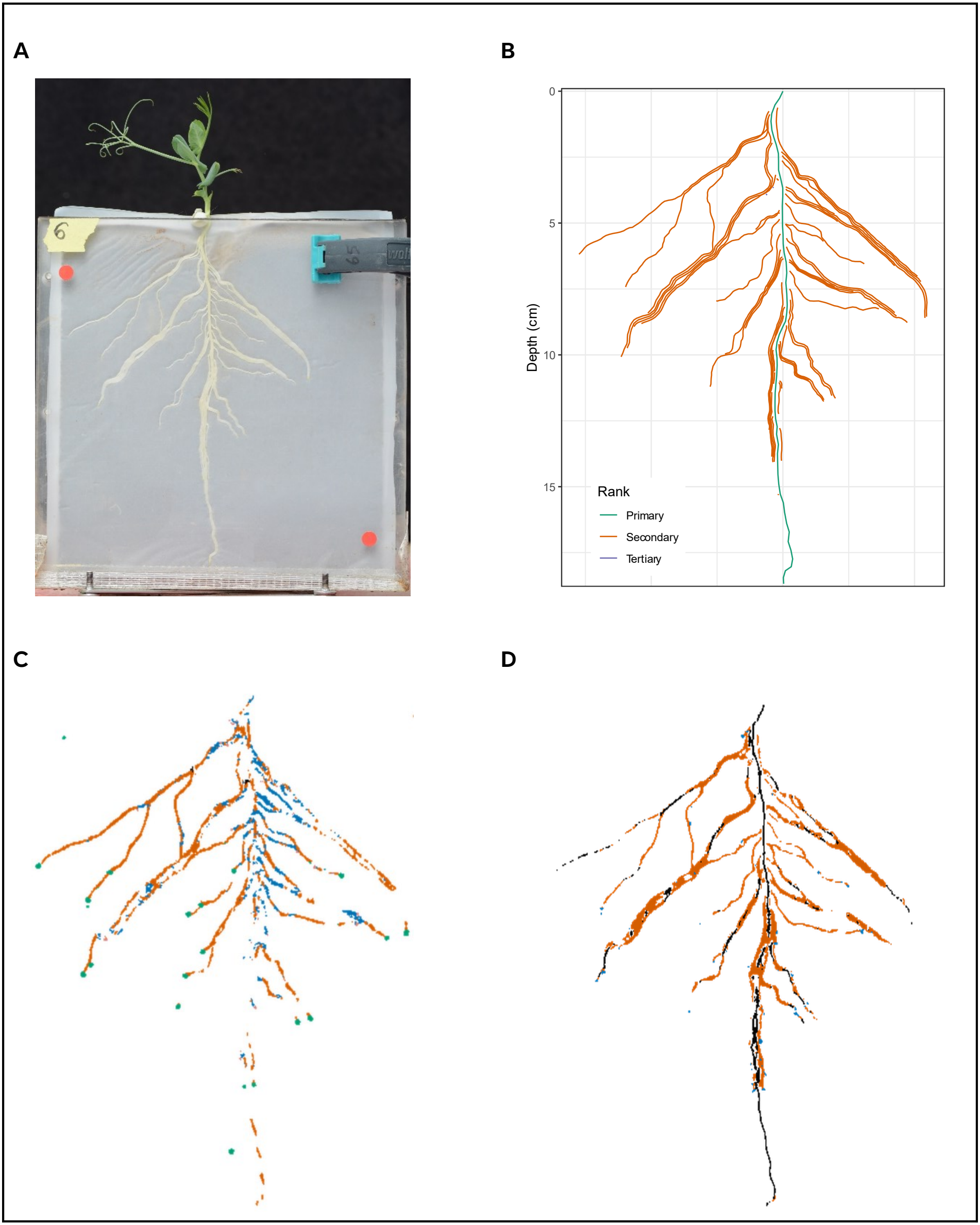
Illustration of the analysis process for the root system architecture of the pea. (A) Photograph of a pea seedling at the BBCH12 stage grown in a rhizobox. The red sticker (diameter: 0.8 cm) serves as a scale. (B) Root system analysis obtained using ImageJ and SmartRoot software (shown with R software); these RSML files serve as a reference for fine-tuning. The roots are classified in the following order: primary (green), secondary (orange) and tertiary (purple). (C) Inference of the root architecture generated by the RootNav 2.0 model (Yasrab et al.), without fine-tuning, and (D) with fine-tuning, using the pea-specific (*Pisum sativum L.*) dataset generated here.

Foundation models, i.e. large networks pre-trained on broad and diverse datasets and adaptable to new tasks with little or no task-specific training (Bommasani et al., 2021), could provide this robustness and avoid species-specific annotation. Such a model would be adaptable to new species with little or no additional annotation (Bommasani et al., 2021). Promptable general-purpose models such as the Segment Anything Model (Kirillov et al., 2023) are beginning to be explored on plant images, including root time series (Abbey and Meroz, 2026), but their performance on low-contrast, soil-grown roots remain to be established. Building such a model would require large shared annotated datasets, for which the RSML format provides a common basis (Lobet et al., 2015). Beyond the traditional root traits (TRT) analysed here, algorithmic root trait extraction (ART; Shoaib et al., 2025) enable the identification of ‘latent features’, such as the precise location, size and density of root clusters, that go beyond human visual perception and standard geometric definitions. The use of unsupervised learning algorithms to characterise these complex spatial patterns makes it possible to capture architectural information that is denser and more stable than traditional metrics (Shoaib et al., 2025). The use of such tools paves the way toward high-throughput phenotyping, thereby overcoming the technological bottleneck associated with manual analysis (Weihs et al., 2024; Yasrab et al., 2019). Such characterisation, combining TRT and ART, should become a cornerstone of varietal selection to ensure yield stability in the face of water stress events intensified by climate change (Shoaib et al., 2025). The automated identification of root ideotypes that optimise resource uptake is in line with the objectives of the ‘second green revolution’ for more resilient agriculture (Ge et al., 2025; Weihs et al., 2024).

## 5. CONCLUSION

Under climate change, drought episodes occur with increasing frequency, affecting crop development from the seedling stage through to yield formation. Although pea yield is highly sensitive to water deficit during flowering and seed filling, early root development is also significantly affected. Because roots play a critical role in resource acquisition yet remain understudied, identifying root-driven tolerance mechanisms at early stages is crucial for breeding resilient varieties. In this context, root system architecture during early growth and subsequent reproductive performance under water deficit were evaluated in two pea varieties characterised by contrasting levels of drought tolerance.

Under water deficit, distinct spatial deployment strategies were observed between the two genotypes. The tolerant variety exhibited higher lateral root expansion within the deeper soil strata. In contrast, lateral root development in the upper, more dehydrated strata remained equivalent across water regimes in the sensitive variety. At the reproductive stage, responses to water deficit also differed: although the elite variety (CAPTUR) reached phenological milestones faster, reflecting historical breeding progress, the reference variety (KAYANNE) displayed higher stability under water deficit, exhibiting lower yield loss and maintaining seed biochemical composition. Overall, root system architecture modifications at early stages demonstrate distinct root foraging strategies, which are associated with contrasting tolerance levels to water deficit at later stage.

These findings provide a proof of concept for integrating early-stage root foraging strategies into crop breeding programs, highlighting depth-stratified lateral root expansion as a key trait for drought resilience. To accelerate such selection pipelines, the integration of artificial intelligence for high-throughput root image analysis offers promising opportunities to process large datasets. However, current AI-based image segmentation and phenotyping models remain limited by computational constraints and phenotypic noise in complex soil matrices, requiring further optimisation before fully automated high-throughput root selection can be implemented. Ultimately, these results open concrete perspectives for leveraging root system architecture to breed more drought-tolerant pea ideotypes adapted to future climate conditions.

## Abbreviations

BBCH: Biologische Bundesanstalt für Land- und
Forstwirtschaft, Bundessortenamt und Chemische Industrie
DAP: Days after Pollination
DD: Degree-Days
DM: Dry Mass
FC: Field Capacity
FSSA: Final Stage in Seeds Abortion
LMM: Linear Mixed Model
N1: First reproductive node
F_N-1_: last leaf of the vegetative stage
RSA: Root system architecture
RT-qPCR: Reverse Transcriptase quantitative real-time Polymerase Chain Reaction
TT: Thermal Time
Var: Variety
VWC: Volumetric Water Content
WD: Water Deficit
WS: Water Status
WW: Well-Watered

## ACKNOWLEDGMENTS

We thank Vincent Lebeurre for his technical assistance. We are grateful to the seed companies KWS Momont, Lemaire Deffontaines and RAGT Semences for fruitful scientific exchanges and for providing seeds of the pea varieties analysed in this study. We also thank all members of the SEVE team (EBI, Université de Poitiers) for fruitful discussions and their contributions.

## AUTHOR CONTRIBUTIONS

Mathias Coulon : Conceptualisation, Data curation, Formal analysis, Investigation, Methodology, Visualisation, Writing - Original Draft ; Léo Bunel : Conceptualisation, Data curation, Formal analysis, Investigation, Visualisation; Caroline Artault, Benoît Porcheron, Mariane Chedid and Jordan Mousset : Formal analysis, Investigation; Jean Pylouster, Bruno Mercier and David Helbert : Investigation, Conceptualisation ; Joan Doidy : Conceptualisation, Methodology, Supervision, Writing - Review & Editing ; Nathalie Pourtau : Conceptualisation, Methodology, Supervision, Writing - Review & Editing, Funding acquisition ; Cécile Vriet : Conceptualisation, Methodology, Supervision, Writing - Original Draft, Funding acquisition.

