## Supplementail Figure 1; Supplementail Figure 2 and Supplementail table1 for "LINKING EARLY ROOT SYSTEM ARCHITECTURE TRAITS TO DROUGHT TOLERANCE IN PEA"

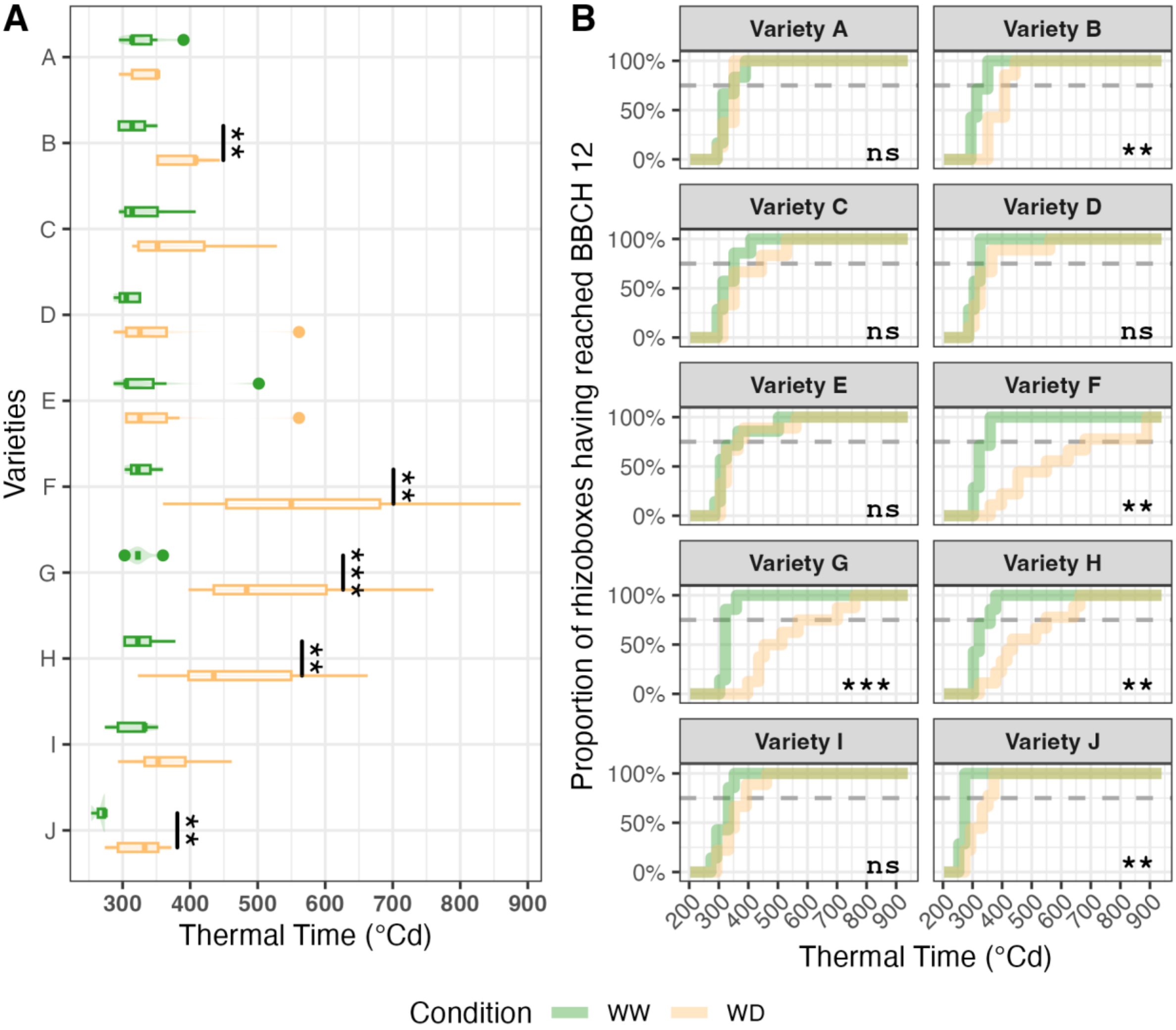


**Supp. Figure 1. Thermal time required to reach the BBCH 12 stage for ten spring pea varieties.** Plants were grown under well-watered (WW, 80% FC) or water deficit (WD, 40% FC) conditions. **(A)** Data are displayed as box plots overlaid with violin plots, and **(B)** as cumulative proportion of plants reaching the BBCH 12 stage over thermal time (°Cd). $n$ = 7-9 per condition and variety, from a preliminary screening. Asterisks indicate significant differences between water conditions within each variety, based on a Kruskal–Wallis test followed by Dunn’s post hoc test with FDR correction (*, $p < 0.05$; **, $p < 0.01$; ***, $p < 0.001$; ****, $p < 0.0001$).

| | **80% FC** | **40% FC** |
| --- | --- | --- |
| **KAYANNE** | 344.8°Cd | 377.6°Cd |
| **CAPTUR** | 367.7°Cd | 478.0°Cd |

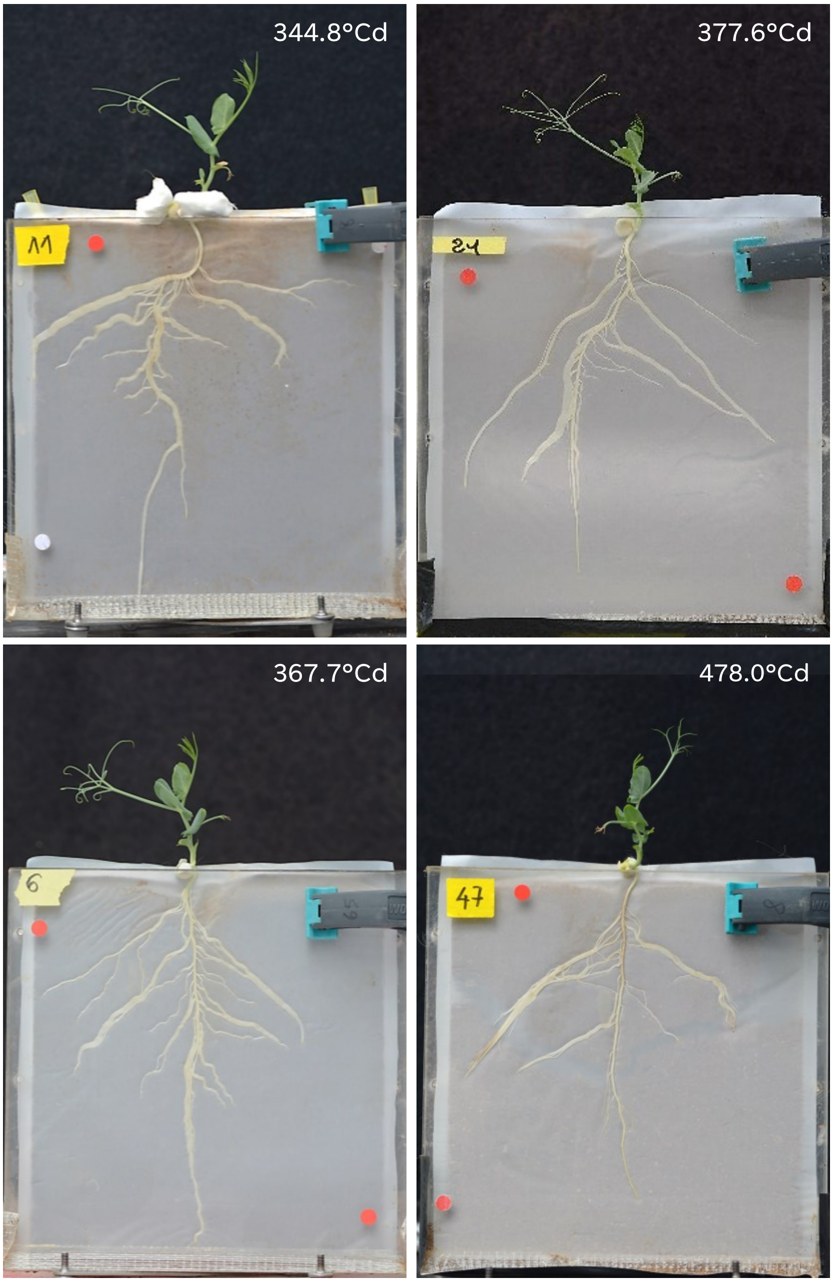


**Supp Figure 2. Representative photographs of KAYANNE and CAPTUR pea plants grown in rhizoboxes.** Plants were grown under well-watered (WW, 80% FC) or water deficit (WD, 40% FC) conditions and harvested at the BBCH 12 stage. Values in the upper right corner of each photograph represent the mean cumulative thermal time (°Cd) required to reach the BBCH 12 stage. The red sticker is used as scale, the diameter being 8 mm.

**Supp Table 1. List of primers used for quantifying gene expression by RT-qPCR.**

| Gene | Gene ID | Forward primer | Reverse Primer | Reference |
| --- | --- | --- | --- | --- |
| ***PsP5CS2*** | Psat7g240160 | CCATGCCAGATACAGTCGGTAGC | CAAGAACAGGGATTCTTGTTGACTC | (Zdunek-Zastocka et al., 2021) |
| ***PsRD29*** | Psat0s2227g0040 | GAAGTGGGGTTGTAGAACAGG | GCTCGATCTTCACCAGG | (Li et al., 2013) |
| ***PsCABII*** | Psat7g092000 | TACTTGACTGGAGAGTTCCCCG | AAAGCACCCAACATAGCCCATC | (Lu et al., 2020) |
| ***PsRbcS*** | Psat3g205240 | CCTATTTGCCACCATTGAC | TGGTGACTTGTTGTGCTCAC | (Lu et al., 2020) |
| ***PsTFIIA*** | Psat5g118600 | GCAACCTCCTTCTCCTTGGAT | TCTTCCCGTCCTTCCACATAA | (Die et al., 2010) |
